# Structural basis of archaeal ribosome-associated quality control

**DOI:** 10.64898/2026.12.29.775986

**Authors:** Philip Jonas Göhmann, Lukas Sušac, Alfredo Cabrera-Orefice, Tamina Sens, Robert Tampé

**Affiliations:** Institute of Biochemistry, Biocenter, Goethe University Frankfurt, Max-von-Laue-Str. 9, 60438 Frankfurt/M., Germany; Institute of Biochemistry, Faculty of Medicine, Justus Liebig University Giessen, Friedrichstr. 24, 35392 Giessen, Germany; Cluster of Excellence SubCellular Architecture of Life (SCALE), Goethe University Frankfurt, 60438 Frankfurt/M., Germany

**Keywords:** ribosome quality control, Archaea, aRqc2, cryo-EM, peptidyl-tRNA, ribosome-associated chaperone FKBP26, anti-association factor aIF6

## Abstract

Ribosome-associated quality control (RQC) safeguards protein homeostasis by resolving stalled ribosomes bearing aberrant nascent chains. Although Rqc2/NEMF-family proteins orchestrate RQC across bacteria and eukaryotes, the structural organization of the archaeal machinery remains unknown. Here, we determined cryo-EM structures of the archaeal RQC factor aRqc2 bound to the large ribosomal subunit from *Sulfolobus acidocaldarius*, capturing peptidyl-tRNA in P-site-like and A/P-site-like conformations. The structures reveal a conserved architecture in which the NFACT domains engage peptidyl-tRNA, while the coiled-coil middle domain anchors aRqc2 to the ribosome. Distinct tRNA configurations are accompanied by rearrangements of the NFACT domains, revealing the conformational plasticity of Rqc2-family complexes. We further identified a conserved loop of ribosomal protein uL16 that becomes ordered in the P-site-like state and is positioned adjacent to the tRNA 3’-CCA end, suggesting that uL16 may contribute to tRNA organization. Proteomic and structural analysis revealed the association of aIF6 with the archaeal aRqc2–50S complex, whereas aIF5A was not detectably enriched under the conditions examined. Finally, we localized the archaeal chaperone FKBP26 at the ribosomal exit tunnel, where a putative arginine–rRNA interaction resembles the proposed ribosome-binding mode of bacterial trigger factor. These findings establish a structural framework of archaeal RQC and reveal both conserved principles and lineage-specific features of ribosome-associated quality control.

## Introduction

Ribosome-associated quality control (RQC) safeguards protein homeostasis by recognizing and processing ribosomes that stall during aberrant translation. Stalling can arise from truncated or damaged messenger RNAs (mRNAs), as well as other defects that interrupt translation, leaving an incomplete nascent chain covalently attached to tRNA on the large ribosomal subunit. These obstructed ribosome complexes must be resolved to prevent sequestration of translation-competent ribosomes and the accumulation of potentially toxic nascent chains. Following ribosome subunit splitting, dedicated RQC factors engage the large ribosome–peptidyl-tRNA complex and promote the processing and eventual degradation of the aberrant nascent chain (Filbeck et al, 2022). RQC therefore represents an essential layer of translational quality control, and its failure has been linked to proteostasis defects and neurological disease, including neuromuscular disorders caused by mutations in the RQC factor NEMF (Martin et al, 2020).

A central component of RQC is the conserved Rqc2/NEMF family of proteins. Structural and biochemical studies in bacteria and eukaryotes have established a common principle: Rqc2-family factors engage both the large ribosomal subunit and the obstructing peptidyl-tRNA, providing a structural framework for the recognition and processing of stalled ribosomal complexes (Crowe-McAuliffe et al, 2021; Filbeck et al, 2021; Lyumkis et al, 2014; Shao et al, 2015; Shen et al, 2015). Rqc2-family proteins can also promote mRNA-independent extension of the aberrant nascent chain by recruiting aminoacyl-tRNAs to the large subunit and facilitating successive rounds of peptidyl transfer and tRNA repositioning (Crowe-McAuliffe et al, 2021; Filbeck et al, 2021; Lytvynenko et al, 2019; Osuna et al, 2017). In eukaryotes, Rqc2-mediated alanine/threonine tailing generates C-terminal alanine and threonine (CAT) tails (Patil et al, 2023; Thrun et al, 2021). These extensions promote downstream quality-control processes, including exposure of nascent-chain lysines for ubiquitination by the E3 ligase Ltn1/Listerin and, in some contexts, acting as degradation signals themselves (Kostova et al, 2017; Osuna et al, 2017; Patil et al, 2023; Shen et al, 2015; Sitron & Brandman, 2019; Thrun et al, 2021; Udagawa et al, 2021). In bacteria, RqcH generates C-terminal alanine tails that can be directly recognized by ClpXP, providing a distinct route from Rqc2-mediated nascent-chain modification to degradation (Lytvynenko et al, 2019). Thus, although the downstream machinery differs, Rqc2-family proteins couple recognition of obstructed large ribosomal subunits to mRNA-independent nascent-chain extension and subsequent quality control.

The discovery of RqcH-mediated RQC in bacteria was particularly significant because Rqc2/NEMF homologues are broadly distributed, suggesting that Rqc2-centered quality control has ancient evolutionary origins (Lytvynenko et al, 2019). Despite this shared principle, the structural organization and accessory machinery of RQC differ between bacteria and eukaryotes. In bacteria, RqcH associates with RqcP, which contributes to stabilization of the P-site-like tRNA (Crowe-McAuliffe et al, 2021; Filbeck et al, 2021). In eukaryotes, eIF5A promotes peptidyl transfer during CAT-tail synthesis, whereas eIF6 associates with the large ribosomal subunit and acts as an anti-reassociation factor (Tesina et al, 2023).

This divergence raises a fundamental evolutionary question: which features define the ancestral Rqc2-centered RQC machinery, and which represent lineage-specific solutions to the same mechanistic problem? Archaea provide a crucial, previously missing perspective to address this gap. An NEMF/Rqc2-related protein, originally annotated as RqcH, has been reported in archaeal genomes (Lytvynenko et al, 2019). However, the presence of an NFACT-C domain, characteristic of eukaryotic NEMF/Rqc2, supports its classification as archaeal Rqc2 (aRqc2) and suggests an architectural relationship to eukaryotic Rqc2. Despite this evolutionary connection, it has remained unclear whether aRqc2 associates with the archaeal large ribosomal subunit, how it engages and positions peptidyl-tRNA, and which accessory factors are involved in archaeal RQC. In particular, it is unknown whether the dynamic tRNA-handling properties and accessory-factor association observed in bacteria and eukaryotes are conserved in Archaea or reflect lineage-specific adaptations.

To address these questions, we established a homologous expression and purification strategy in the archaeal model organism *Sulfolobus acidocaldarius* to isolate native aRqc2-containing ribosome complexes. Combining cryo-EM with proteomic analysis, we sought to define how aRqc2 engages the archaeal large ribosomal subunit, how it accommodates distinct peptidyl-tRNA configurations, and which additional factors associate with the complex. This approach captures two structural states, with peptidyl-tRNA occupying P-site-like and A/P-site-like positions, and reveals how the NFACT domains accommodate these configurations within a conserved ribosome-bound architecture. It also uncovers an ordered uL16 loop adjacent to the tRNA 3’-CCA end, suggesting a contribution to tRNA organization. Beyond the core complex, our analyses identify the anti-association factor aIF6 and reveal the archaeal chaperone FKBP26 positioned at the ribosome exit tunnel. The latter engages rRNA through an arginine-mediated interaction, exposing a functional parallel between archaeal FKBP26 and the bacterial trigger factor despite their distinct structural architectures. Together, this study provides structural and evolutionary implications for archaeal RQC, as well as housekeeping chaperone systems.

## Results

### Archaeal aRqc2 engages the ribosome through a conserved architecture

To define the molecular organization of archaeal RQC, we isolated native aRqc2–50S complexes from *S. acidocaldarius* by affinity purification of C-terminally FLAG-tagged aRqc2. Initial cryo-EM analyses revealed pronounced heterogeneity of the 50S particles, including the previously described instability of 23S rRNA helix 68 (Wang et al, 2023). Most particles retained a tRNA in the E site, whereas the peptidyl-tRNA was resolved only at its 3’-CCA end, and aRqc2 density was not readily apparent (Extended Data Fig. 1). We therefore applied focused three-dimensional classification to enrich for particles containing the aRqc2–peptidyl-tRNA complex (Extended Data Fig. 2).

This analysis resolved two distinct states in which aRqc2 associates with the large ribosomal subunit and peptidyl-tRNA (Fig. 1a–c). In state A, the tRNA adopts a P-site-like conformation, whereas in state B it adopts an A/P-site-like conformation. Attempts to further subclassify the particles according to the conformation of the E-site tRNA substantially reduced particle numbers and precluded reliable characterization of potential interactions between aRqc2 and the E-site tRNA. Nevertheless, the overall architecture of the aRqc2–50S complex is conserved between the two states. The peptidyl-tRNA is positioned between the NFACT-N and NFACT-R domains of aRqc2, while the CC-M domain extends toward the base of the uL11 stalk, positioning aRqc2 above the sarcin-ricin loop (SRL).

**Fig. 1.**
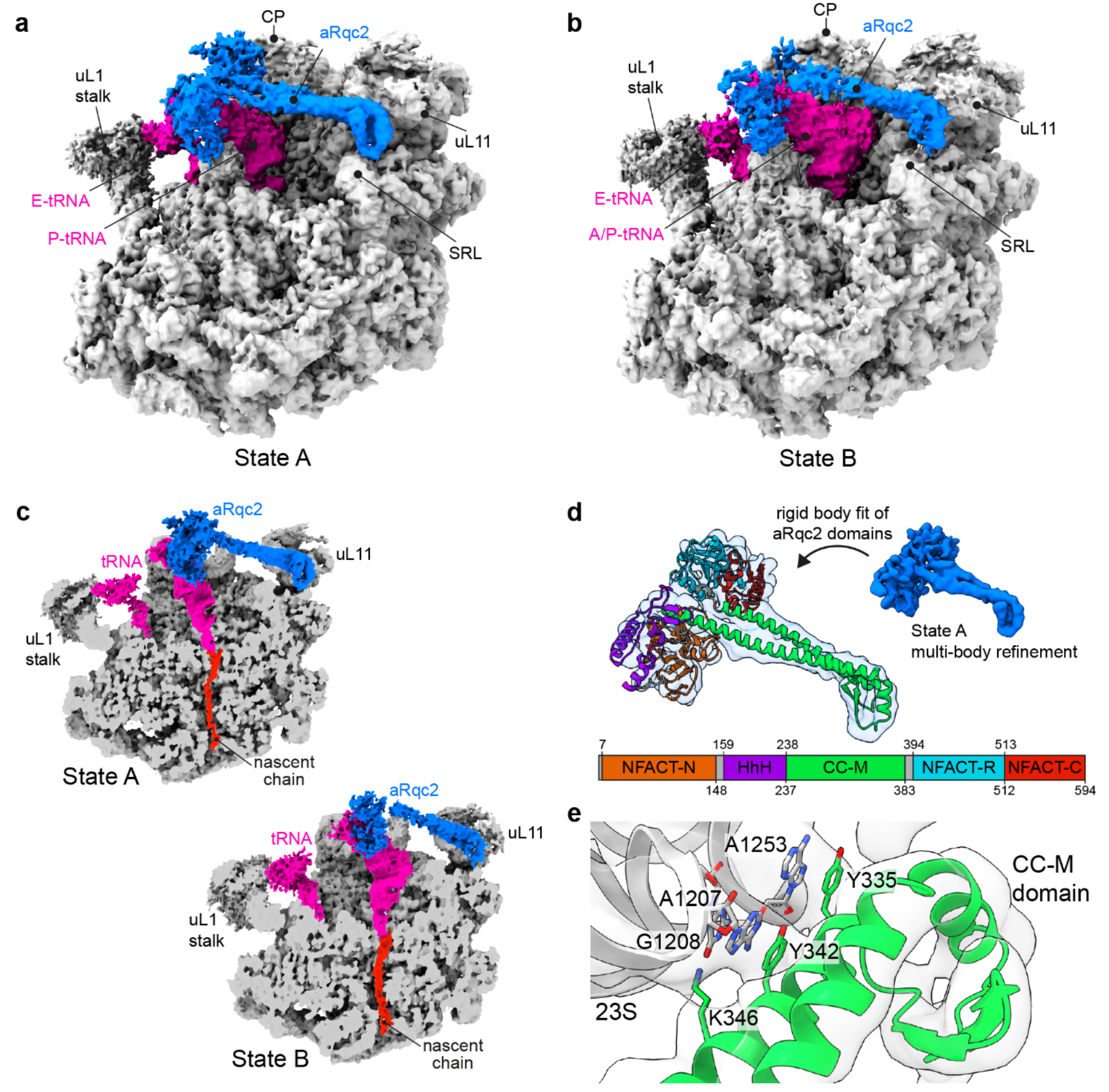
Cryo-EM structures reveal distinct ribosomal states and the ribosome-binding interface of *S. acidocaldarius* aRqc2. **a**,**b**, Cryo-EM density maps of aRqc2 bound to the 50S ribosomal subunit in the presence of E-site and P-site tRNAs, showing the (**a**) P/P-site-like conformation (state A) and (**b**) A/P-site-like tRNA conformation (state B). The 50S subunit, tRNAs, and aRqc2 are shown in gray, magenta, and blue, respectively. **c**, Views of states A and B rotated by 40°, with the ribosomal density removed to reveal the nascent polypeptide chain (red). **d**, Domain architecture of aRqc2 fitted into the multibody-refined cryo-EM density map of state A. Individual domains are colored according to the color key. **e**, Molecular model of the interface between the CC-M domain of aRqc2 and the uL11 stalk, based on the multibody-refined density map of state A. Y335 and Y342 are positioned to form stacking interactions with A1253 and A1207, respectively, whereas K346 is positioned near G1208.

The structures of state A and B were reconstructed at average resolutions of 3.1 Å and 3.3 Å, respectively (Extended Data Fig. 3). Despite the overall quality of the maps, both aRqc2 and the associated tRNA exhibited substantial conformational flexibility. To resolve the individual domains of aRqc2, we focused on the better-defined state A and performed particle subtraction followed by multibody refinement in RELION (Nakane et al, 2018). The NFACT-N–HhH module, the CC-M domain, and the NFACT-R–NFACT-C module could each be fitted as separate structural units into the resulting density, using the AlphaFold3 prediction as a starting model (Fig. 1d).

The CC-M domain provides a defined anchor point on the large ribosomal subunit. Multibody refinement using a mask encompassing the CC-M domain and the adjacent region of the uL11 stalk yielded a local resolution of approximately 4.2 Å and revealed a distinct interaction surface between aRqc2 and the 23S rRNA (Fig. 1e and Extended Data Fig. 3d). Two aromatic residues of aRqc2, Y335 and Y342, are positioned to stack against A1253 of helix 44 and A1207 of helix 43, respectively. This arrangement closely resembles the corresponding interface in yeast Rqc2, where Y515 and F522 engage the 25S rRNA in an analogous configuration (Tesina et al, 2023). The yeast interface additionally involves K526 and G1245, corresponding to K346 and G1208 in *S. acidocaldarius*. Although the density does not permit an unambiguous assignment of the proposed K346–G1208 interaction, K346 occupies a position compatible with an analogous contact.

Thus, archaeal aRqc2 engages the large ribosomal subunit through a defined CC-M–rRNA interface while positioning peptidyl-tRNA between its NFACT domains. The close similarity to the interface of yeast Rqc2 identifies this ribosomal anchor as a conserved architectural feature of Rqc2-family complexes.

### aRqc2 accommodates distinct peptidyl-tRNA configurations

The two archaeal RQC states reveal substantial conformational flexibility within aRqc2, allowing the complex to accommodate distinct peptidyl-tRNA configurations (Fig. 2a). The coiled-coil architecture of the CC-M domain provides a ribosomal anchor while permitting the N-terminal (NFACT-N and HhH) and C-terminal (NFACT-R and NFACT-C) regions of aRqc2 to adopt different relative orientations. In the A/P-site-like state, the C-terminal domains are less well resolved, consistent with increased conformational heterogeneity. By contrast, the N-terminal NFACT-N–HhH module remains sufficiently well-defined to reveal a change in orientation of approximately 10° relative to state A.

**Fig. 2.**
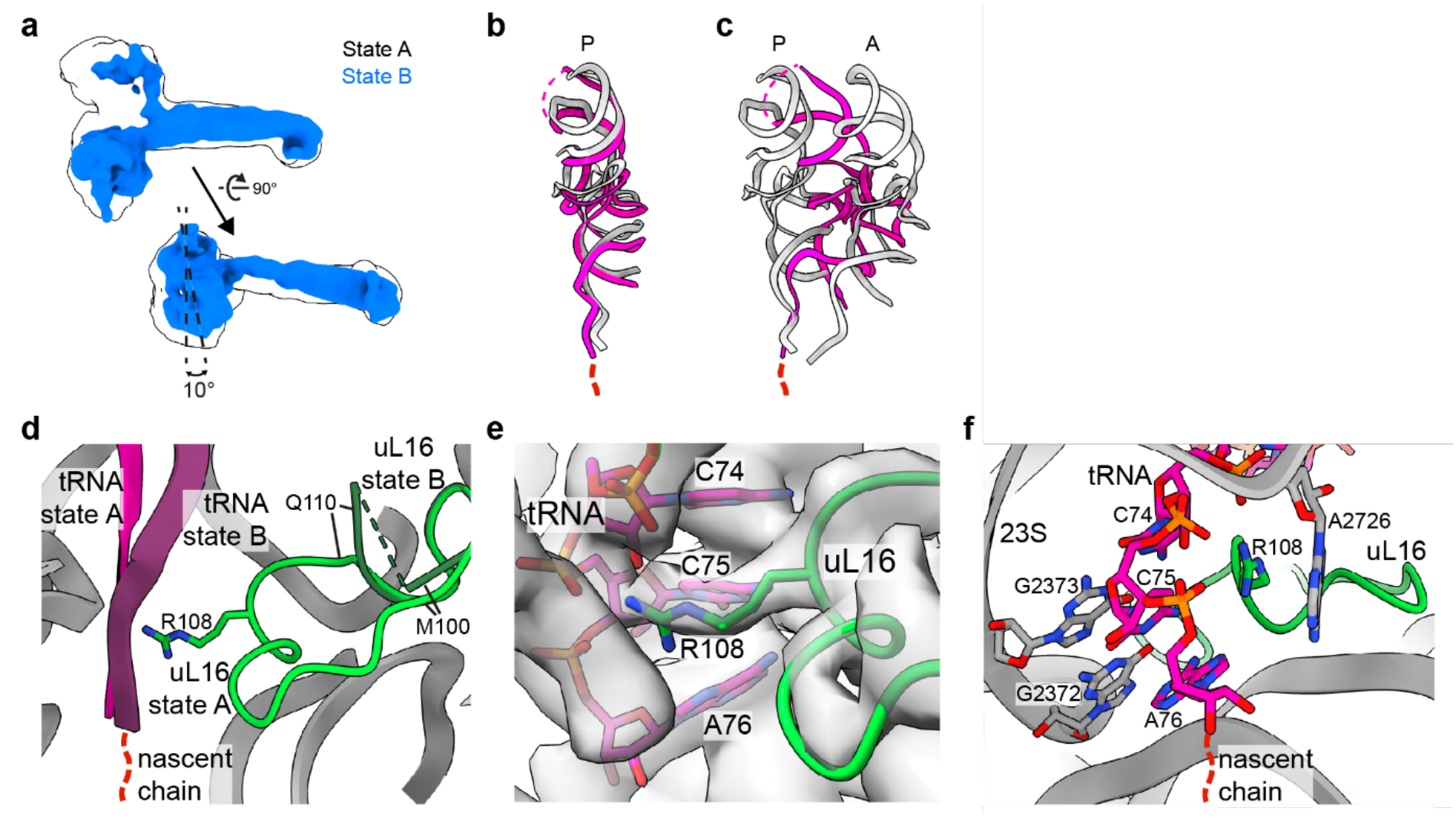
aRqc2 flexibility accompanies state-dependent tRNA repositioning and uL16 rearrangement. **a**, Comparison of aRqc2 conformations in states A and B. The CC-M domain accommodates an approximately 10° rotation of the NFACT/HhH domain, whereas the NFACT-R/NFACT-C region is less well resolved in state B. The state A density map (black) is overlaid with the state B density map (blue). Both maps were Gaussian-filtered in UCSF ChimeraX (σ = 2 Å). **b,c**, Superposition of the tRNAs in state A (**b**) and state B (**c**) with the canonical tRNA positions observed in a polyuridine-programmed *S. acidocaldarius* 70S ribosome (PDB: 8HKY)**. d**, Molecular models highlighting the uL16 M100–Q110 loop, which is resolved in state A but not in state B. **e**, Cryo-EM density map for state A with the molecular models for uL16 (green) and P/P-tRNA (magenta). **f**, Molecular model of the uL16–P/P-tRNA, highlighting the proximity of R108 to C74 and C75 at the tRNA 3’-CCA end.

We compared the two tRNA positions with a previously determined structure of the *S. acidocaldarius* ribosome programmed with polyuridine (Wang et al, 2023). In state A, the tRNA occupies a position closely resembling that of canonical P/P-tRNA; we therefore refer to this conformation as P-site-like tRNA (Fig. 2b). The anticodon region is not resolved, precluding direct definition of its position. Nevertheless, positioning the anticodon arm in its canonical orientation would result in a steric conflict with the NFACT-N domain, suggesting that this region is displaced toward the E-site (Extended Data Fig. 4a). Similar distortions of the anticodon region have been observed in bacterial and eukaryotic RQC complexes (Crowe-McAuliffe et al, 2021; Filbeck et al, 2021; Tesina et al, 2023).

In state B, the tRNA is rotated such that its elbow approaches the position occupied by canonical A/A-site tRNA (Fig. 2c). We therefore refer to this conformation as A/P-site-like. Although no canonical archaeal A/P-tRNA structure has yet been reported, comparison with the A/P-site-like tRNA observed in bacterial RQC reveals a similar elbow position (Extended Data Fig. 4b) (Crowe-McAuliffe et al, 2021). The archaeal anticodon arm, however, is displaced further toward the P-site. Together, these structures demonstrate that aRqc2 accommodates distinct peptidyl-tRNA geometries, consistent with conformational adaptability being a conserved feature of Rqc2-family complexes. Nevertheless, the precise tRNA positions differ among the three domains of life.

The distinct tRNA configurations are accompanied by a rearrangement of the uL16 loop spanning residues 100–110, which is resolved in state A but not in state B (Fig. 2d,e). uL16 is highly conserved between Archaea and eukaryotes (Klauck et al, 2006), and the corresponding loop in yeast (residues 102–112) has previously been described as generally disordered but essential for viability (Hofer et al, 2007). Notably, the sequence AGADRLQ is identical in yeast (residues 106–112) and *S. acidocaldarius* (residues 104–110), highlighting the conservation of this segment. In the archaeal RQC structure, R108 is positioned adjacent to the 3’-CCA end of the P-site-like tRNA, in a configuration that allows for interactions with the tRNA backbone of C74 and C75 (Fig. 2f). The state-specific visibility of the uL16 loop therefore raises the possibility that this conserved ribosomal element contributes to the structural environment of peptidyl-tRNA in the P-site-like configuration.

### aIF6 associates with archaeal RQC, whereas aIF5A is not detectably enriched

The distinct accessory factors associated with bacterial and eukaryotic RQC prompted us to investigate the protein composition of the archaeal complex. In bacteria, RqcP contributed to stabilization of the P-site-like tRNA, whereas eIF5A promotes peptidyl transfer during eukaryotic CAT-tail synthesis (Crowe-McAuliffe et al, 2021; Filbeck et al, 2021; Tesina et al, 2023). Since no additional tRNA-associated factor was apparent in our cryo-EM reconstructions, we examined the protein composition of the isolated archaeal complexes to identify components that might not have been structurally resolved.

We performed independent aRqc2 immunoaffinity isolations followed by sucrose-density gradient centrifugation and mass spectrometry (Fig. 3a–c). The aRqc2 signal was detected in the 50S fraction, confirming the recovery of aRqc2–associated large ribosomal subunits, although a substantial fraction of free aRqc2 remained in the top fraction. Comparison of the input, affinity-purification eluate, top fraction, and 50S fraction revealed no detectable enrichment of aIF5A in the 50S fraction (Fig. 3c). This observation is consistent with the absence of discernible aIF5A density in the cryo-EM reconstructions.

**Fig. 3.**
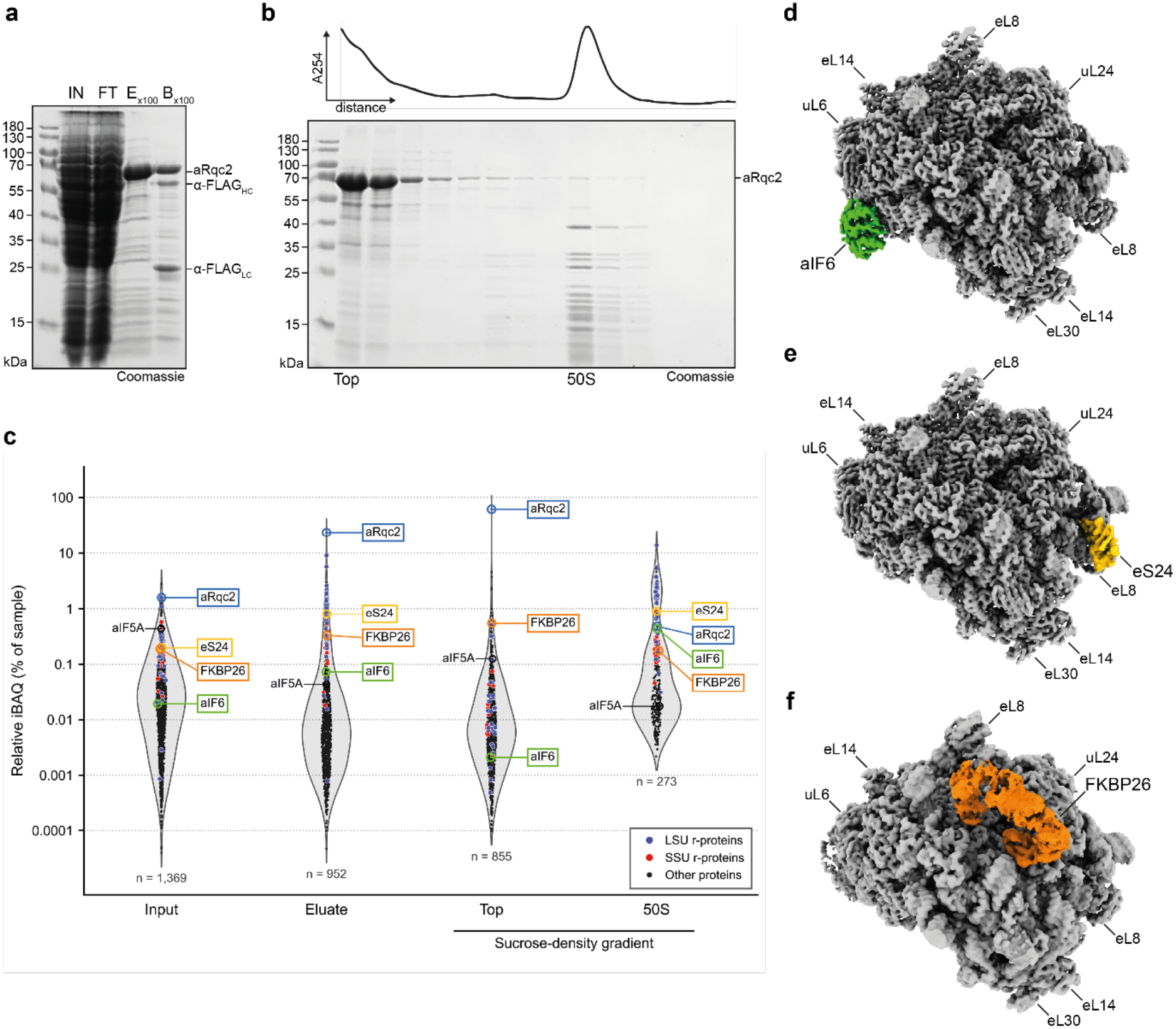
aRqc2 associates with a defined set of 50S-associated factors. **a**, SDS–PAGE analysis of proteins co-immunoprecipitated with aRqc2. Input (IN), flow through (FT), eluate (E), and beads (B). **b**, Sucrose-density gradient analysis (10–30%, w/v) of the aRqc2 eluate. Individual fractions were analyzed by SDS–PAGE. **c**, Mass-spectrometry-based analysis of the aRqc2 input and eluate, as well as the top and 50S fractions from the sucrose-density gradient. Protein abundance is expressed as iBAQ intensity normalized to the summed iBAQ intensities of all proteins detected in each sample. Only proteins detected in at least two of three biological replicates are included; the number of proteins identified in each sample is indicated. aRqc2, aIF5A, aIF6, eS24, and FKBP26 are highlighted. Small (SSU) and large (LSU) ribosomal subunit proteins are shown in red and purple, respectively. **d–f**, Cryo-EM density maps of the 50S ribosomal subunit (gray) after focused classification, showing additional densities assigned to (**d**) aIF6 (green), (**e**) eS24 (yellow), and (**f**) FKBP26 (orange).

In contrast, mass spectrometry and focused three-dimensional classification identified aIF6 associated with the aRqc2-containing 50S complex (Fig. 3d). aIF6 is an established anti-reassociation factor (Benelli et al, 2009), and its association with the archaeal complex parallels the recruitment of eIF6 to eukaryotic RQC (Tesina et al, 2023).

We also detected the small-subunit protein eS24 in the aRqc2-associated 50S fraction (Fig. 3e). eS24 occupies a position between H10 and H15, in proximity to eL8. However, its presence does not appear to be specific to RQC, as equivalent eS24 density is also observed in an RQC-independent *S. acidocaldarius* ribosome structure (Wang et al., 2023). We therefore interpret eS24 as a component of the ribosome material present in the preparation rather than as a specific RQC-associated factor.

Together, these analyses establish the association of aIF6 with the isolated archaeal aRqc2–50S complex, whereas aIF5A is not detectably enriched under the conditions examined. Whether aIF5A participates in other archaeal RQC states, including complexes with alternative tRNA configurations, remains unresolved.

### FKBP26 engages a conserved ribosomal docking site near the exit tunnel

The aRqc2 preparation also revealed a prominent crescent-shaped density near the ribosomal exit tunnel (Fig. 3f). Mass spectrometry identified the corresponding protein (UniProt Q4JB00) as a long-type FK506-binding protein (FKBP). Long-type FKBPs have molecular masses of approximately 26–30 kDa, compared with 17–18 kDa for short-type FKBPs (Martinez-Hackert & Hendrickson, 2011; Maruyama et al, 2004). The *S. acidocaldarius* protein has a molecular mass of approximately 27 kDa and corresponds to the protein previously designated FKBP26 in *Methanococcus jannaschii*. We therefore use the designation FKBP26 in accordance with this nomenclature.

FKBP26 comprises an FK506-binding domain, an insert-in-flap (IF) domain, and a C-terminal domain (CTD) (Fig. 4a). The FK506-binding domain is a peptidyl-prolyl *cis/trans* isomerase (PPIase) domain related to human FKBP12. The CTD mediates homodimerization and distinguishes long-type FKBPs from short-type proteins, which lack this domain (Martinez-Hackert & Hendrickson, 2011; Maruyama et al, 2004). Without the CTD, archaeal FKBPs are structurally related to the bacterial chaperone SlyD and likewise contain an IF domain. The IF domain has been implicated in client substrate binding and chaperone activity (Martinez-Hackert & Hendrickson, 2011; Maruyama et al, 2004; Quistgaard et al, 2016; Zoldak et al, 2024). Fragmented density adjacent to the IF domain is compatible with a nascent-chain substrate, although its limited definition does not permit assignment of a specific substrate or functional interaction (Fig. 4b).

**Fig. 4.**
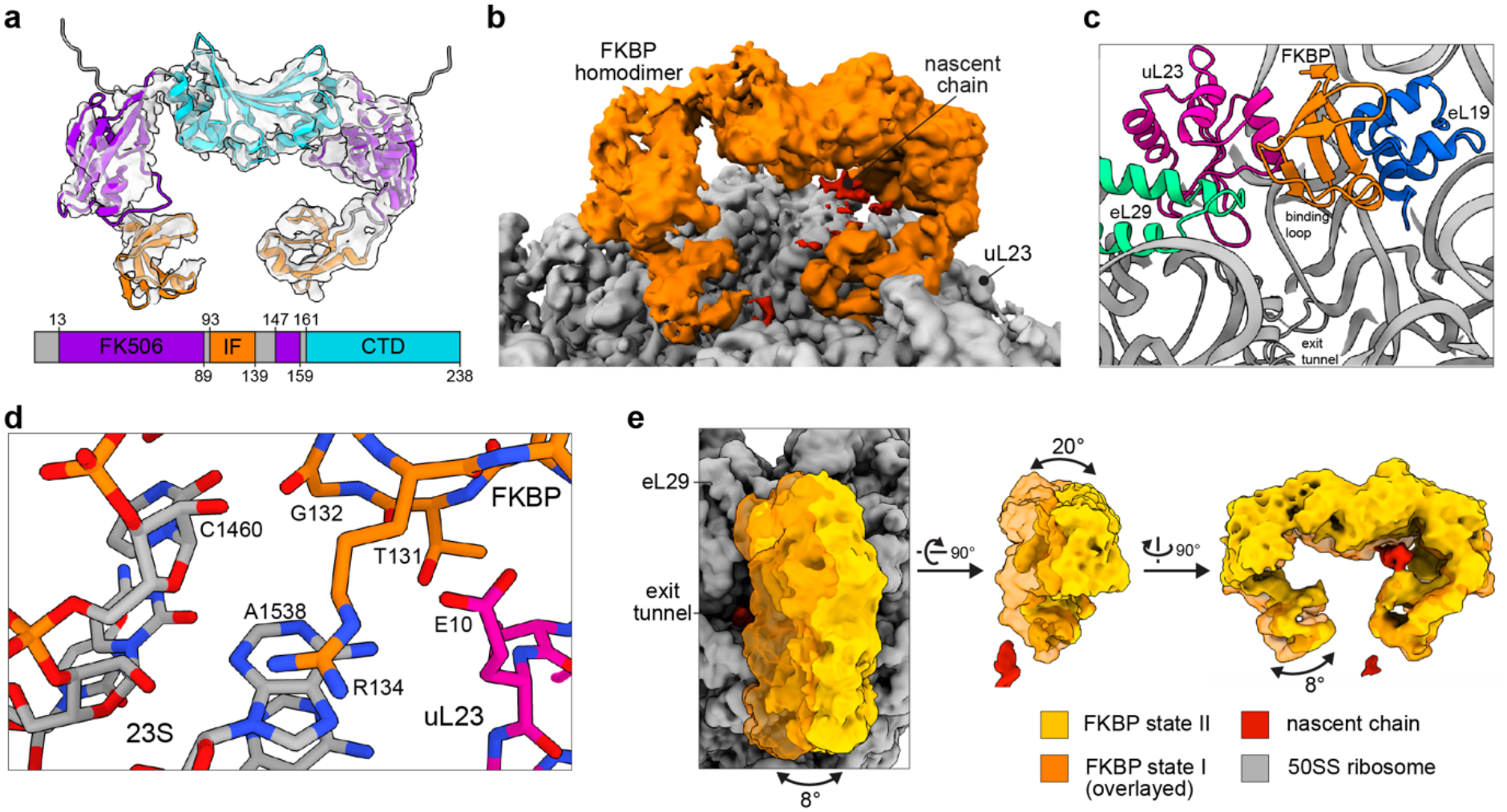
A flexible FKBP26 homodimer engages the ribosome exit tunnel. **a**, Domain architecture of the FKBP26 homodimer fitted into the cryo-EM density map of state I. Individual domains are colored according to the color key. **b**, Cryo-EM density map showing the FKBP26 homodimer (orange) bound to the 50S ribosomal subunit (gray) in state I. The map is displayed at a lower contour level to visualize additional fragmented density attributed to the nascent polypeptide chain (red). **c**, Molecular model of the FKBP26–ribosome interface, highlighting the FKBP26 IF domain (orange) and its contacts with the ribosomal proteins eL19 (blue), uL23 (magenta), and eL29 (green). **d**, Molecular model of the proposed interaction between the FKBP26 docking loop and the 23S rRNA, showing the position of R134 relative to A1538. **e**, Superposition of the FKBP26 cryo-EM density maps from state I and II, illustrating the conformational flexibility of the homodimer. The flexible linker connecting the IF domain to the FK506-binding domain allows dfferent relative orientations of the IF domains with the homodimer.

The IF domain provides the principal ribosome-binding interface and is positioned adjacent to eL19, uL23, and eL29 (Fig. 4c). A short loop comprising residues T131–R134 is positioned at the interface with uL23 and 23S rRNA (Fig. 4d). T131 is positioned to form a potential hydrogen bond with E10 of uL23, while G132 lies near C1460 of the 23S rRNA. Most prominently, R134 is positioned to contact A1538 of the rRNA. R134 is conserved among archaeal FKBP26 proteins (Extended Data Fig. 5), suggesting that this region contributes to ribosome recruitment.

Strikingly, the FKBP26 binding mode resembles the ribosome docking mechanism of the bacterial trigger factor. In *Escherichia coli*, the corresponding uL23 residue E18 is required for trigger-factor association, and the trigger-factor binding site includes an arginine positioned to contact an exposed rRNA adenosine near uL23 (Akbar et al, 2021; Kramer et al, 2002). A similar arginine–adenosine interaction was observed in a chimeric complex between *E. coli* trigger factor and the 50S subunit from *Haloarcula marismortui* (Ferbitz et al, 2004). Although FKBP26 is structurally unrelated to trigger factor, its R134 residue is positioned to engage an exposed rRNA adenosine at an analogous position adjacent to uL23. Thus, two structurally unrelated ribosome-associated molecular chaperones appear to exploit a similar ribosomal surface and a related arginine–rRNA interaction for ribosome recruitment.

The two FKBP26 subunits display pronounced conformational asymmetry. The IF domain of the ribosome-proximal subunit is well defined, whereas that of the second subunit is poorly resolved, indicating substantial conformational flexibility. Focused three-dimensional classification further identified an alternative conformation in which the ribosome-anchored IF domain remains in place, while the FK506 binding domains, the CTD, and the second IF domain undergo large-scale rearrangement (Fig. 4e). This mobility is consistent with the flexibility junction between the FK506-binding and IF domains observed in structures of the free FKBP26 dimer (Martinez-Hackert & Hendrickson, 2011). The structure therefore reveals how a defined ribosomal anchor can coexist with substantial mobility of the distal domains of a ribosome-associated chaperone.

## Discussion

Our structural and proteomic analyses provide a molecular framework for archaeal ribosome-associated quality control and extend the structural understanding of Rqc2-family complexes across the three domains of life. The archaeal aRqc2–50S complex reveals a conserved architecture in which the NFACT-N and NFACT-R domains organize peptidyl-tRNA, while the CC-M domain anchors aRqc2 to the large ribosomal subunit. Despite substantial sequence divergence and differences in accessory-factor associations, this arrangement closely parallels the organization of bacterial RqcH and eukaryotic NEMF/Rqc2 (Crowe-McAuliffe et al, 2021; Filbeck et al, 2021; Lyumkis et al, 2014; Shao et al, 2015; Shen et al, 2015; Tesina et al, 2023). The coordinated engagement of the ribosome and peptidyl-tRNA therefore emerges as a conserved architectural principle of Rqc2-family complexes, providing a structural basis for organizing nascent chain-bearing tRNA on the large ribosomal subunit (Fig. 5).

**Fig. 5.**
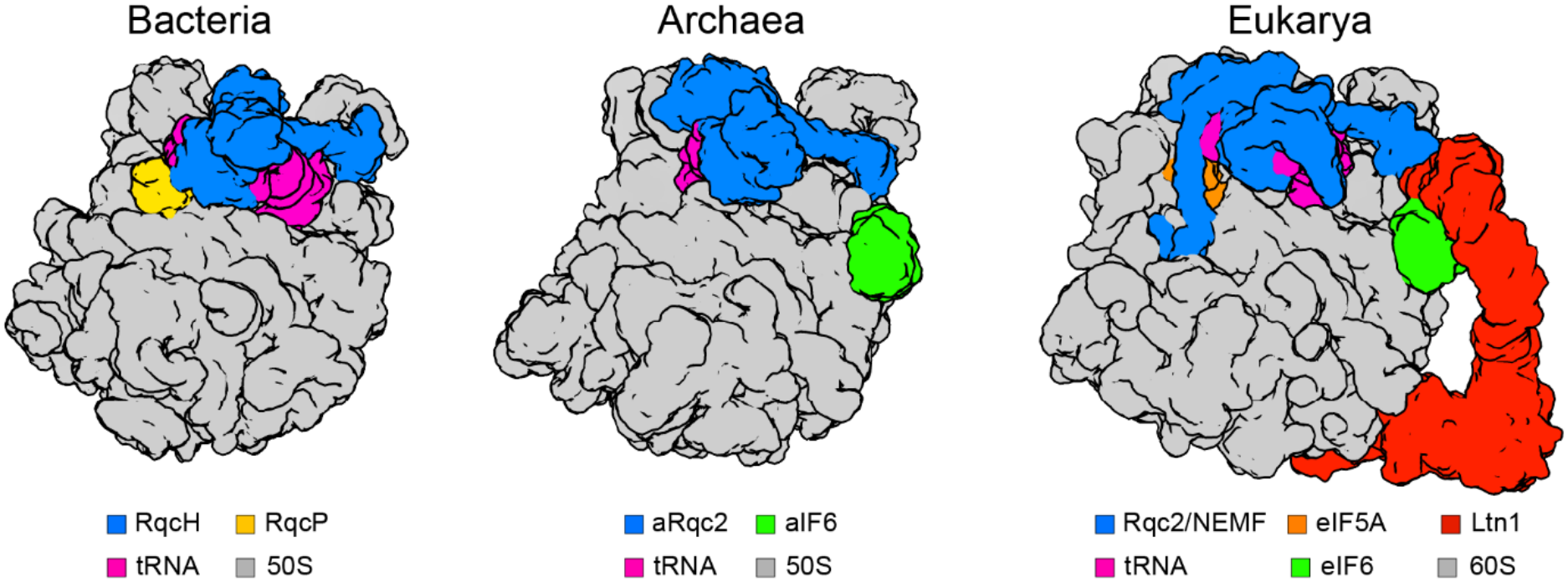
A conserved and dynamic core of Rqc2-mediated ribosome-associated quality control. Across bacteria, Archaea, and eukaryotes, Rqc2-family factors engage the large ribosomal subunit and position peptidyl-tRNA through conserved NFACT domains, while the CC-M domain provides a ribosomal anchor. Transitions between P-site-like and A/P-site-like tRNA configurations illustrate the conformational plasticity of this conserved machinery. Accessory factors associated with RQC have diversified across evolutionary lineages. In bacteria, RqcP contributes to stabilization of the P-site tRNA, whereas eIF5A has been proposed to promote peptidyl transfer during eukaryotic CAT-tail synthesis. In the archaeal complexes analyzed here, aIF5A was not detectably enriched in the isolated aRqc2–50S fraction, and no corresponding density was resolved in the cryo-EM structures. The uL16 loop is resolved in the P-site-like state and may contribute to positioning the tRNA 3’-CCA end. Finally, aIF6 associates with archaeal RQC, paralleling the recruitment of eIF6 in eukaryotes and suggesting a potential connection to ribosome anti-reassociation.

Beyond this conserved architecture, the archaeal structures reveal substantial conformational adaptability. aRqc2 accommodates peptidyl-tRNA in P-site-like and A/P-site-like conformations, accompanied by changes in the relative orientation of domains connected through the CC-M coiled coils. Comparable conformational heterogeneity accompanies tRNA repositioning in bacterial RqcH and eukaryotic Rqc2 (Crowe-McAuliffe et al, 2021; Filbeck et al, 2021; Tesina et al, 2023). The recurrence of these features across Archaea, bacteria, and eukaryotes suggests that conformational plasticity is an intrinsic property of Rqc2-family complexes. Rather than functioning as a static scaffold, aRqc2 can accommodate distinct peptidyl-tRNA geometries while maintaining its association with the large ribosomal subunit. Although the structures do not establish the temporal order or directionality of these conformational changes, they do provide a structural basis for understanding how Rqc2-family factors accommodate tRNA repositioning during RQC.

The ribosomal anchoring mechanism provides a further link across evolution. In archaeal aRqc2, Y335 and Y342 are positioned to engage 23S rRNA through aromatic stacking interactions at the base of the uL11 stalk, closely resembling the corresponding interface in yeast Rqc2 (Tesina et al, 2023). Thus, despite substantial sequence divergence, archaeal and eukaryotic Rqc2 recognize a related ribosomal surface. Together with the conserved NFACT-mediated organization of peptidyl-tRNA, this interaction reinforces the view that ribosomal anchoring and tRNA positioning constitute an evolutionarily conserved architectural feature of Rqc2-family RQC.

In contrast to this conserved architectural core, the accessory machinery associated with RQC appears to have diversified. In bacteria, RqcP contributes to stabilization of the P-site-like tRNA, whereas eIF5A promotes peptidyl transfer during eukaryotic CAT-tail synthesis (Crowe-McAuliffe et al, 2021; Filbeck et al, 2021; Tesina et al, 2023). In the archaeal complexes analyzed here, aIF5A was not detectably enriched in the isolated aRqc2–50S fraction, and no corresponding density was resolved in the cryo-EM reconstructions. These observations indicate that aIF5A is not a prominent, stably associated component of the captured complexes; however, they do not rule out transient or state-specific recruitment. In fact, eIF5A is not observed in every state of the eukaryotic RQC cycle (Tesina et al, 2023), suggesting that accessory-factor occupancy may depend on the conformational and functional state of the complex. Moreover, our structures do not capture a state containing both P- and A-site tRNAs, limiting the conclusions regarding potential roles of aIF5A at other stages of archaeal RQC.

The archaeal structures also point to a possible contribution of the ribosome itself to tRNA organization. The conserved uL16 loop becomes ordered in the P-site-like state, positioning R108 adjacent to the 3’-CCA end of the tRNA. The reported ordering of the homologous uL16 element in the yeast Rqc2 structure further raises the possibility that this ribosomal feature contributes to the structural environment of RQC-associated tRNA beyond Archaea. Whether the loop directly stabilizes the tRNA or instead becomes ordered as a consequence of tRNA positioning remains to be determined. Nevertheless, its state-dependent visibility suggests that the ribosome itself may contribute to shaping the tRNA-binding environment of Rqc2-family complexes, rather than serving solely as a platform for RQC-factor recruitment.

The association of aIF6 provides a complementary example of a potentially conserved accessory function. Archaeal aIF6 is an established anti-reassociation factor (Benelli et al, 2009), and its association with the Rqc2–50S complex parallels the recruitment of eIF6 in eukaryotic RQC (Tesina et al, 2023). This finding connects archaeal RQC to the machinery that prevents premature ribosomal subunit reassociation, although the functional contribution of aIF6 to the archaeal complex remains to be determined. Together, these observations support a model in which a conserved Rqc2-centered core operates within a more variable accessory environment, with factor recruitment and mechanistic contributions potentially differing across evolutionary lineages and functional states.

How archaeal RQC directs aberrant nascent chains toward degradation remains unresolved. Bacteria and eukaryotes employ distinct downstream pathways, including protease-dependent recognition of C-terminal alanine-rich tails and ubiquitin-dependent quality-control pathways in eukaryotes (Bengtson & Joazeiro, 2010; Lytvynenko et al, 2019; Patil et al, 2023; Thrun et al, 2021). Whether archaeal aRqc2 promotes a corresponding polyalanine extension and how such products are subsequently recognized and processed downstream remain outstanding open questions. Our structural and proteomics studies therefore define the organization and conformational adaptability of the archaeal RQC complex while leaving room for further investigations into how ribosome-associated quality control is coupled to downstream nascent-chain processing and degradation.

A major challenge in dissecting archaeal RQC is the intrinsic difficulty of preserving and capturing stalled ribosomes in their native molecular context. In *S. acidocaldarius*, 70S ribosomes dissociate into subunits upon cell lysis, precluding direct analysis of intact stalled ribosomes, collision complexes, and polysomes (Sens et al, 2026). Moreover, established experimental approaches for characterizing RQC in bacteria and eukaryotes cannot readily be transferred to Archaea. Consequently, although the aRqc2-bound 50S structures provide an unprecedented molecular view of the archaeal RQC machinery, fundamental questions remain about how these particles relate to intact stalled ribosomes in vivo and how aRqc2 coordinates with ribosome rescue with nascent-chain processing and degradation.

An unexpected finding of this study is the identification of FKBP26 in the ribosome-associated preparation, which provides further insights into the chaperone environment surrounding archaeal RQC. We do not interpret FKBP26 as an RQC-specific factor; rather, its association is consistent with a role as a ribosome-associated chaperone, analogous to the detection of the trigger factor in bacterial RqcH preparations (Crowe-McAuliffe et al, 2021; Filbeck et al, 2021). Nevertheless, its structure reveals a striking convergence in ribosomal recruitment.

FKBP26 uses its IF domain to engage the ribosome adjacent to uL23, with R134 positioned to contact an exposed adenosine of the 23S rRNA. Although the bacterial trigger factor adopts a structurally distinct architecture, it docks at a closely related site and likewise employs an arginine–rRNA interaction (Akbar et al, 2021; Ferbitz et al, 2004; Kramer et al, 2002). This similarity suggests that structurally unrelated chaperones can exploit a common ribosomal surface and related molecular interactions for recruitment. The pronounced mobility of the distal FKBP26 domains further suggests that a defined ribosomal anchor can be combined with substantial conformational flexibility, potentially allowing the chaperone to engage emerging nascent chains while remaining tethered to the ribosome. Thus, the FKBP26 chaperone structure provides an example of convergent ribosomal recruitment despite fundamentally different chaperone architectures and offers a structural perspective on how ribosome-associated chaperones may support protein biogenesis in Archaea.

Together, our findings establish a structural framework for archaeal RQC and reveal how a conserved aRqc2-centered core integrates ribosomal anchoring, NFACT-mediated organization of peptidyl-tRNA, and conformational adaptability, thereby providing a common architectural basis for Rqc2-family function across the three domains of life. Around this core, accessory-factor associations reveal both parallels with eukaryotic RQC and potential lineage-specific adaptations. The state-specific ordering of the uL16 loop points to a contribution by the ribosome itself to tRNA organization, while the association of aIF6 links archaeal RQC to the anti-reassociation machinery that is also found in eukaryotes. Finally, FKBP26 illustrates how distinct ribosome-associated chaperones can converge at related recruitment sites to support nascent-chain handling. Archaeal RQC therefore provides an evolutionarily informative system for understanding how a conserved, conformationally adaptable quality control machinery operates within a diverse accessory environment and how stalled translation may be coordinated with downstream quality-control pathways.

## Methods

### Constructs

The archaeal expression plasmid psVA_ara_ (van der Kolk et al, 2020) and a DNA fragment encoding aRqc2 with a C-terminal GS linker, a 3C protease cleavage site, and a single FLAG tag (1xFLAG; synthesized by IDT) were amplified via PCR. The linearized plasmid was digested with DpnI and purified by agarose gel electrophoresis. The resulting psVA_ara_-aRqc2 plasmid was generated by Gibson assembly (New England Biolabs).

### Transformation and growth conditions

*S. acidocaldarius* MW001 cells (Wagner et al, 2012) were transformed with the psVA_ara_-aRqc2 plasmid by electroporation as described previously (van der Kolk et al, 2020). Cultures were grown in Brock medium (Brock et al, 1971) supplemented with 0.1% (w/v) NZ-Amine and 0.2% (w/v) D-xylose. Cells were harvested during exponential growth at an optical density at 600 nm (OD_600_) of approximately 0.8. Cultures were rapidly cooled by mixing them with an equal volume of ice and collected by centrifugation at 4,500 × g for 20 min at 4 °C. Cell pellets were resuspended in wash buffer (20 mM HEPES-KOH, pH 7.2, 60 mM KCl, and 10 mM MgCl_2_) and collected by centrifugation at 4,500 × g for 1 h at 4 °C. The resulting pellets were flash-frozen in liquid nitrogen and stored at –75 °C.

### aRqc2-FLAG Immunoprecipitation

Frozen cell pellets were thawed in an equal volume of immunoprecipitation (IP) buffer (20 mM HEPES-KOH, pH 7.2, 60 mM KCl, 10 mM MgCl_2_, and 1 mM DTT) and subsequently flash-frozen in liquid nitrogen. Cells were disrupted manually by grinding with aluminum oxide powder (twice the dry cell pellet mass) in a mortar pre-cooled to –25 °C. Additional IP buffer was added during grinding to maintain a workable suspension. Cell debris and aluminum oxide were removed by two consecutive centrifugation steps at 30,000 × g for 30 min each. Protease inhibitor mix HP (Serva) and RiboLock RNase inhibitor (40 U ml^-1^; Thermo Fisher Scientific) were added after the first centrifugation step. The resulting supernatant was incubated with pre-washed anti-FLAG M2 magnetic beads (Thermo Fisher Scientific) for 90 min at 4 °C with rotation. Beads were subsequently washed three times with IP buffer, and bound complexes were eluted with 0.3 mg ml^-1^ FLAG peptide (Merck) in IP buffer for 45 min at 4 °C. Eluates were clarified by centrifugation at 16,000 × g for 5 min and 4 °C before downstream analysis.

### Sucrose-density gradient centrifugation

aRqc2-FLAG immunoprecipitation eluates were fractionated by sedimentation through 10– 30% (w/v) sucrose density gradients prepared in IP buffer lacking DTT. Gradients were centrifuged at 20,000 rpm for 14 h at 4 °C using an SW41 rotor (Beckman Coulter). Fractions (0.5 ml) were collected using a Piston Gradient Fractionator (Biocomp Instruments), with absorbance at 254 nm monitored throughout fractionation. For SDS–PAGE analysis, fractions were precipitated by adding an equal volume of ice-cold acetone and incubating on ice for 30 min. Samples were centrifuged at 16,000 × g for 10 min at 4 °C, and the supernatants were discarded. Pellets were dried at 45 °C for 30 min, resuspended in SDS loading buffer, and separated by SDS–PAGE using 12% gels. Proteins were visualized by Coomassie staining.

### Mass spectrometry analysis

For mass spectrometry analysis, 100 µg of protein from cell lysates and 25 µl of each immunoprecipitation eluate were subjected to reduction, alkylation, and overnight digestion with trypsin/Lys-C at 37 °C. Peptides were purified using the iST kit (PreOmics). For analysis of sucrose-density gradient fractions, fractions of interest were washed and concentrated through multiple rounds of filtration using 10-kDa Amicon Ultra centrifugal filters (Millipore) at 4 °C to remove residual sucrose and exchange the buffer to 50 mM Tris-HCl, pH 8.0. In the final step, samples were washed with LYSE solution (PreOmics) and concentrated to approximately 50 µl. Reduction, alkylation, digestion, and peptide purification were performed as described above. The resulting peptides were dried in a Concentrator Plus (Eppendorf) using V-AQ mode at 45 °C for 2.5 h, resuspended in 20 µl of LC-LOAD solution (PreOmics), and subjected to LC–MS/MS analysis.

Peptides were separated using an UltiMate 3000 RSLCnano system (Thermo Fisher Scientific). From each sample, 5 µl of peptide solution was loaded onto a PepMap Neo trap column (Thermo Fisher Scientific) at a flow rate of 15 µl min^-1^ for 5 min for concentration and desalting. Peptides were subsequently separated on a 25-cm × 150-µm inner-diameter analytical column (Extend, C18, ProtumLink) maintained at 50 °C. Separation was performed over a 60-min run using a linear gradient of solvent A (0.15% formic acid in water) and solvent B (0.15% formic acid in acetonitrile) at a flow rate of 0.5 µl min^-1^ as follows: 5% B for 0–5 min, 5–10% B for 5–7.5 min, 10–35% B for 7.5–45 min, 35–90% B for 45–48 min. The column was subsequently washed at 90% B for 5 min and re-equilibrated at 5% B for 7 min. During the washing step and the first part of re-equilibration (48–57 min), the flow rate was increased to 0.8 µl min^-1^.

Mass spectrometry was performed on an Orbitrap Eclipse Tribrid mass spectrometer (Thermo Fisher Scientific) operating in positive-ion mode, with an electrospray voltage of 2.1 kV and an ion transfer tube temperature of 275 °C. Data-dependent acquisition was performed using a Top30 method with collision-induced dissociation (CID). MS1 spectra were acquired in the Orbitrap at a resolution of 75,000 (at m/z 200) over a mass range of m/z 375–1500, with an automatic gain control (AGC) target of 3 × 10⁶ and an automatic maximum injection time. The RF lens was set to 30%, and MS1 spectra were recorded in profile mode. Precursors with charge states of 2–7 and a minimum intensity of 5 × 10³ were selected for fragmentation. After fragmentation, precursor ions were dynamically excluded for 30 s (±10 ppm; isotopes excluded). Precursors were isolated using a quadrupole isolation window of 1.6 m/z and fragmented in the ion trap in rapid scan mode. CID was performed at a normalized collision energy of 35%, with an activation Q of 0.25 and an activation time of 10 ms. The MS2 AGC target was set to 2.5 × 10⁴ (250%), with a dynamic maximum injection time. MS2 spectra were recorded in centroid mode.

Raw data were analyzed using FragPipe (v23.1) (Kong et al, 2017; Teo et al, 2021). Spectra were searched against the *S. acidocaldarius* reference proteome from UniProt (UP000001018) using the LFQ-MBR workflow. Trypsin (strict) was specified as the protease, allowing up to two missed cleavages. Carbamidomethylation of cysteines (+57.02 Da) was set as a fixed modification, whereas methionine oxidation (+15.99 Da) and protein N-terminal acetylation (+42.01 Da) were set as variable modifications. Label-free quantification was performed using IonQuant (Yu et al, 2021) with LFQ and MaxLFQ algorithms and match-between-runs enabled; normalization was disabled. Peptide- and protein-level false discovery rates (FDRs) were controlled at 1%. All other parameters were kept at their default settings. Initial data inspection, filtering and sorting was done in Microsoft Excel.

Relative molar abundances were estimated using an approach equivalent to intensity-based absolute quantification (iBAQ) (Schwanhäusser et al, 2011). For each protein, the intensity reported in each sample of the *combined_protein.tsv* file (sum of all identified peptide ions) was divided by its number of theoretical peptides using an in-house R script. Theoretical peptides were obtained by *in silico* tryptic digestion of the target database sequences (no missed cleavages, 6–30 amino acids) with the Bioconductor packages Biostrings (Pagès et al, 2026) and cleaver (Gibb, 2026). After removal of common contaminants, zero intensities were treated as missing values and not imputed. iBAQ values were expressed as a percentage of the summed iBAQ of each replicate (relative iBAQ) and averaged for proteins quantified in at least two of three biological replicates. The resulting distributions were plotted on a log_10_ scale.

### Cryo-EM grid preparation and data acquisition

For cryogenic electron microscopy (cryo-EM), 3 µl of aRqc2-FLAG immunoprecipitation eluate was applied to glow-discharged Quantifoil carbon R1.2/R1.3 grids with a 2-nm continuous carbon support film (300-mesh). After a 30-s wait, grids were blotted for 5 s and plunge-frozen in liquid ethane using a Vitrobot Mark IV (Thermo Fisher Scientific) operated at 4 °C and 100% relative humidity.

Cryo-EM data were collected on a 200-kV Glacios transmission electron microscope (Thermo Fisher Scientific) equipped with a Falcon 3EC direct electron detector (Thermo Fisher Scientific) operated in counting mode. Dose-fractionated movies were recorded at a nominal magnification of 150,000×, corresponding to a calibrated pixel size of 0.95 Å. Movies were acquired at a dose rate of 0.8 e^−^ pixel^-1^ s^-1^ for a total exposure time of 33.35 s, fractionated into 24 frames, and corresponding to a cumulative electron dose of approximately 28 e^−^ Å^-2^.

### Cryo-EM image processing

Cryo-EM data were processed using cryoSPARC (Punjani et al, 2017). Movie frames were aligned by motion correction, and contrast transfer function (CTF) parameters were estimated using standard cryoSPARC workflows. Initial particle selection was performed by blob picking from a subset of micrographs. The resulting particles were subjected to two-dimensional classification and heterogeneous refinement. After homogeneous refinement, the resulting 50S map was used to generate templates for template-based particle picking.

Template-picked particles were extracted using a box size of 384 pixels at a sampling rate of 0.95 Å per pixel. The particles underwent heterogeneous refinement, followed by global CTF refinement. Particles with low particle scale factors were excluded from subsequent processing. The remaining particles were subjected to homogeneous refinement and Fourier-cropped to a box size of 128 pixels at a sampling rate of 2.85 Å per pixel for subsequent three-dimensional classification. The complete classification and particle-selection strategy are summarized in Extended Data Figs. 2, 6, and 7.

The final particle stacks corresponding to both FKBP26 states and the RQC complexes were subjected to three-dimensional auto-refinement in RELION 5.0.1 (Burt et al, 2024). Particle stacks were subsequently transferred using UCSF pyem v0.5 (Asarnow et al, 2019). For the RQC state A, signal subtraction was performed using a mask encompassing the ribosome while excluding the uL11 stalk. The resulting particles underwent three-dimensional auto-refinement and multibody refinement in RELION, with Blush regularization enabled. Separate masks were applied to the NFACT domains and the CC-M domain.

### Model building and refinement

The molecular model of the *S. acidocaldarius* large ribosomal subunit was based on the previously determined 50S structure (PDB: 8HKU) (Wang et al, 2023). The model was rigid-body fitted into the corresponding cryo-EM density map using UCSF ChimeraX (Meng et al., 2023). Chain breaks and register errors in the 23S rRNA were corrected using Coot (Emsley et al, 2010).

For the RQC complexes, an AlphaFold 3 model (Abramson et al., 2024) of *S. acidocaldarius* Ala(GGC)-tRNA was rigid-body fitted into the corresponding cryo-EM density maps using UCSF ChimeraX (Meng et al., 2023). The models of both RQC states were subsequently subjected to real-space refinement in PHENIX using phenix.real_space_refine (Liebschner et al., 2019).

For aRqc2, the NFACT-N domain together with the HhH domain, the CC-M domain, and the NFACT-R domain together with the NFACT-C domain were independently rigid-body fitted into the multibody-refined cryo-EM density maps of RQC state A using UCSF ChimeraX (Meng et al., 2023). The aRqc2 and the 23S rRNA forming the uL11 stalk were subsequently subjected to real-space refinement in Phenix using phenix.real_space_refine (Liebschner et al., 2019). The final model was assembled by combining the refined 50S and Ala(GGC)-tRNA models with the aRqc2 and uL11 stalk models obtained from multibody refinement.

The IF-domain of FKBP26 was rigid-body fitted into the cryo-EM density map of FKBP26 state I using UCSF ChimeraX (Meng et al., 2023), followed by real-space refinement in PHENIX using phenix.real_space_refine (Liebschner et al., 2019). Structural models and cryo-EM density maps were visualized and analyzed using UCSF ChimeraX (Meng et al., 2023).

### Data availability

The mass spectrometry proteomics data have been deposited with the ProteomeXchange Consortium via the PRIDE partner repository (Perez-Riverol et al, 2025) under the dataset identifier PXD086562.

Atomic coordinates have been deposited in the Protein Data Bank (PDB) under accession numbers 52AN (aRqc2–50S complex state A), 52AO (aRqc2–50S complex state B), 52AM (50S subunit), 52AQ (eS24–50S complex), 52AP (aIF6–50S complex), and 52AR (FKBP26–50S complex).

Cryo-EM maps have been deposited in the Electron Microscopy Data Bank (EMDB) under accession numbers EMD-101224 (aRqc2–50S state A), EMD-101225 (aRqc2–50S state B), EMD-101223 (50S subunit), EMD-101228 (eS24–50S complex), EMD-101226 (aIF6–50S), and EMD-101229 (FKBP26–50S). The source data of this paper are provided at Goethe University Data Repository (GUDe) with DOI identifier: https://doi.org/10.25716/gude.XXXX. Additional data are available from the corresponding authors upon reasonable request.

## Acknowledgements

The cryo-EM data were collected at the Cryo-EM Infrastructure of the SFB 1507 (Z02 Project). We thank the platform staff for their assistance with cryo-EM data collection. We are grateful to all members of the Institute of Biochemistry for their valuable input and discussion. We also thank Inga Nold and Andrea Pott for their editing and Dr. Simon Trowitzsch for scientific feedback on the manuscript.

## Author contributions

P.J.G. performed the investigation, including all sample preparations, cryo-EM data collection, and data analysis. P.J.G. and L.S. performed single-particle cryo-EM analyses. P.J.G. built and refined the structural models. A.C.-O. performed the proteomic analyses. T.S. contributed materials and expertise in archaeal biology. P.J.G. and R.T. wrote the manuscript, with contributions from all authors. R.T. conceived and supervised the study.

## Additional information

**Extended data** is available for this paper at https:///doi.org/

